# Integrated single-cell and bulk transcriptomic analysis identifies a UPS-stratified cell-derived prognostic signature for triple-negative breast cancer

**DOI:** 10.64898/2026.12.07.771909

**Authors:** Sushree Sangita Kar, Rahul Kumar

## Abstract

Triple-negative breast cancer (TNBC) carries a poor prognosis, and its tumor cells depend heavily on the ubiquitin-proteasome system (UPS) to survive. Prognostic signatures based on the UPS have been derived from bulk tumors, mainly on the basis of predefined UPS genes; therefore, they reflect the average of malignant and nonmalignant cells. In this study, using single-cell data, we defined malignant epithelial cells through inferred copy number changes, scored their UPS activity (AUCell), and stratified them according to their median value (UPS-high versus UPS-low). We selected genes that were differentially expressed between these two groups and were associated with survival. These genes were applied to 117 combinations of machine learning models, and a six-gene (i.e., *KRT16, ASPHD1, EXOSC4, PUF60, RARRES1, HELLS*) UPS-stratified cell-derived prognostic signature was developed. This signature stratified overall survival in the TCGA training cohort and gse58812 and gse96058 validation cohorts independently of age and stage. Applied to tumor epithelium from a spatial cohort, it stratified patients based on survival outcomes (AUC 0.70). High-risk tumors were enriched for ribosome biogenesis, *OXPHOS*, and *MYC* target programs, showed decreased interferon and cytotoxic signaling, and exhibited generally low predicted drug sensitivity, except for PI3K/mTOR and growth factor receptor inhibitors. UPS-high cells transmitted stronger *MIF-CD74* and weaker *MHC-II* signals to the microenvironment. UCPS links expression differences between UPS-High and UPS-Low malignant cells to prognosis in TNBC, and is available as a web-based risk calculator (https://project.iith.ac.in/cgntlab/TNBC_risk_calculator/).

## Introduction

Triple-negative breast cancer (TNBC) is characterized by the absence of estrogen and progesterone receptors and HER2 overexpression and has a worse prognosis than other breast cancers. TNBC has a higher risk of distant recurrence and death than other breast cancers within 5 years after diagnosis. The risk of distant recurrence in TNBC is greatest around 3 years after diagnosis^1^. Therapies such as PARP inhibitors, immune checkpoint inhibitors, and antibody-drug conjugates have expanded the range of treatments available, but challenges remain to realize their full potential^2^. One challenge is that TNBC is highly heterogeneous. It is composed of several transcriptional subtypes^3^, and single-cell profiling has shown that there is also recurrent heterogeneity among neoplastic cells within tumors^4^. The ubiquitin-proteasome system (UPS) is the major pathway for the regulated degradation of intracellular proteins. Ubiquitin is attached to substrates by E1, E2 and E3 enzymes. The latter confer specificity and are removed by deubiquitinases (DUBs). Polyubiquitinated proteins are then degraded by the 26S proteasome. E3 ligases and DUBs mediate the stress response, metabolism and cell-cycle progression, are dysregulated in many cancers and represent targets for drug development^5,6^. Proteasome inhibitors are licensed for use in multiple myeloma and mantle-cell lymphoma, but while they show promise in preclinical models for solid tumors, this has yet to translate to the clinic^7^. TNBC presents a more compelling case than most solid tumors. Proteasome inhibition is selectively lethal for TNBC cells^8^, and TNBC was the breast cancer subtype most sensitive to proteasome inhibition in cell lines and patient-derived xenografts^9^.

These observations led to several prognostic models based on UPS genes. In breast cancer, UPS signatures were created using ubiquitination-related genes^10,11^, deubiquitinases^12^ and mitophagy-related E3 ligases^13^. In TNBC, UPS signatures have been proposed^14,15^, with four genes encoding proteasome subunits (*PSMB1, PSMC1, PSMF1* and *PSMD8*) identified as hubs based on bulk differential expression^16^. All of these studies were based on bulk expression profiles from TCGA, METABRIC or GEO, and most began with sets of pre-selected UPS genes either as candidate genes or to cluster patients. Bulk profiles combine signals from the malignant, stromal and immune cells in the tumor mass, and even simple correlations and clustering can be misleading due to differences in tumor purity^17^. These models effectively capture an average expression level of UPS in the whole tumor. When single-cell data have been added, as for the proteasome assembly chaperone *PSMG3*, they located a gene already chosen from bulk data rather than generating candidates^18^. There are no examples of TNBC prognostic models that are based on the malignant cell type specifically sorted for UPS activity. It is also unknown whether specific genes that characterize a high-UPS activity in malignant cells (which may not necessarily be UPS genes) are prognostically relevant.

In this study, we derived the UPS-stratified cell-derived prognostic signature (UCPS) from the malignant cells themselves. To do so, we first used AUCell^19^ to score each cell with respect to an 802-gene UPS set covering E1, E2 and E3 enzymes, DUBs, proteasome subunits and regulators and used inferred copy-number alterations to identify malignant epithelial cells in the GSE176078 single-cell atlas^20^. Next, we compared UPS-high versus UPS-low malignant cells. We used genes from this comparison that were also differentially expressed in 187 TCGA TNBC tumors and related to survival as input into Mime^21^, a platform that uses 10 machine-learning algorithms and their combinations for comparison. The resultant six-gene UCPS genes (*KRT16, ASPHD1, EXOSC4, PUF60, RARRES1* and *HELLS*) were verified in independent TNBC cohorts and tumor epithelium of a spatially resolved cohort (GSE295934)^22^. Finally, we characterized the immune landscape, malignant-microenvironment crosstalk, and predicted drug response associated with the score and presented it as a web-based risk calculator.

## Methods

### Data acquisition

The scRNA-seq data of triple-negative breast cancer (TNBC) were downloaded from the Gene Expression Omnibus (GEO; accession GSE176078) using the R package TCGAbiolinks^23^. A total of six TNBC tumor samples were analyzed in this study. The UPS gene set was retrieved from a collection of Wang et al.^24^ that compiled 802 UPS-related genes covering E1, E2 and E3 enzymes, deubiquitinases and proteasome subunits. The duplicated genes were removed, leaving 802 unique genes. The bulk RNA-seq profiles and clinical information of TNBC breast tumors from The Cancer Genome Atlas (TCGA-BRCA) were utilized as a training set. GSE58812 (n = 107)^25^ and GSE96058 (n = 151)^26^ are two independent GEO datasets that were employed for external validation. The spatial transcriptomics dataset GSE295934 was applied to validate the results on a spatial level.

### Bulk transcriptomic data processing

The training cohort comprised 187 female TCGA-TCGA patients and available overall survival (OS), and log-transformed TPM values were used for modelling. The same tumors were used to identify potential genes by comparing them with TCGA solid-tissue normal breast samples. Differentially expressed genes were defined by |log2FC| > 1 and Benjamini-Hochberg (BH) adjusted P < 0.05. The OS time was transformed into days in the validation cohorts (GSE58812, microarray; GSE96058, RNA-seq). Patients with missing or non-positive follow-up information were excluded.

### scRNA-seq analysis

Single-cell RNA-seq data of six untreated TNBC samples (CID44041, CID4465, CID4495, CID44971, CID44991, CID4515) were retrieved and imported into Seurat (v5.4.0)^27^ as count matrices. Seurat objects were integrated sample-wise and low-quality cells were filtered out based on the following criteria: nFeature_RNA > 200, nCount_RNA > 500, percent.mito < 20.

Data were normalized (NormalizeData), the top variable features were found (FindVariableFeatures) and scaled (ScaleData) before principal component analysis (PCA). The number of principal components is decided by the cumulative variance and elbow heuristics. Harmony (v1.2.4)^28^ was applied to correct for sample-level batch effects. The Harmony-corrected representations were used to create a shared nearest-neighbor graph (FindNeighbors, dims = 1:20) that was used to perform Louvain clustering (FindClusters, resolution = 0.5).

Cluster-defining markers were identified using FindAllMarkers (Wilcoxon rank-sum test; only.pos = TRUE; min.pct = 0.25; logfc.threshold = 0.25). Cell types like epithelial cells, T cells, B cells, plasma cells, TAMs, DCs, CAFs, pericytes, and endothelial cells were annotated by examining canonical markers, and were visualized using DotPlot.

### Epithelial cell clustering and UPS activity scoring

Epithelial cells were subsetted and reprocessed in Seurat using log-normalisation, selection of 2,000 variable genes (vst), and PCA. The number of PCs was determined from cumulative and incremental variance cut-offs. Following Harmony correction for the samples, cells were clustered at a resolution of 0.5 and visualised by UMAP.

Used AUCell (v1.24.0) to determine the extent of UPS activity in each cell using a curated list of 802 UPS genes. The gene list comprises ubiquitin-activating (E1) and conjugating (E2) enzymes, E3 ligases, deubiquitinases, proteasome subunits and pathway regulators. Ranked the genes by their expression within each cell using AUCell_buildRankings, then used AUCell_calcAUC to calculate the area under the recovery curve across the top 5% ranked genes. Since each cell’s score is determined by its rank alone, the cell scores remain unchanged when limiting the dataset to malignant cells.

### Detection of malignant epithelial cells by inferCNV

Malignant epithelial cells were determined based on inferred copy-number variation (CNV) using InferCNV (v1.18.1)^29^. All non-epithelial cell types from the same tumor were used as normal references. Tumors with fewer than 20 epithelial cells were not analyzed. Reference cell types with fewer than two cells in a tumor were removed. InferCNV was run in “samples” mode with cutoff 0.1. The genes were sorted by chromosome location using the hg38 GENCODE v27 gene-order file. Cluster_by_groups = TRUE, denoise = TRUE and HMM = TRUE, we use the six-state (i6) model. All other parameters remained at default values. For each tumor, only the malignant cells that are found in the inferred CNV from all other epithelial cells were considered for downstream analysis. Each tumor was analyzed separately. The last de-noised inferCNV matrix contains the call for malignancy. Here 1 is the diploid call. We then computed the CNV signal for each cell as the average squared deviation from 1 for all genes called by inferCNV^30^. Epithelial cells with CNV signal above the 95th percentile of the signal among reference cells of that tumor were called malignant and the rest called normal-like. We prefer this strategy over using a global threshold or using the top fraction of epithelial cells, since it is based on the noise level of each tumor and does not determine a priori the number of malignant cells. We assigned labels back to the epithelial Seurat object via cell barcode. If a cell did not have an inferCNV call, it was removed from further analysis along with any tumor with no epithelial cells crossing the threshold.

### UPS stratification of malignant cells

We then considered only malignant cells from this point onwards. For UPS, we used the median value of AUCell scores for all malignant cells (pooled from the tumors that contain them). The cells above the median value comprise the UPS-high group and those at or below the median make up the UPS-low group. We checked that both groups contained cells from each tumor by tabulating group membership by patient.

### Identification of candidate prognostic genes

Seurat’s FindMarkers (Wilcoxon rank-sum test on log-normalized expression) was used to identify differentially expressed genes (DEGs) between UPS-high and UPS-low malignant cells. Genes with an absolute average log2 fold change of at least 0.25 (logfc.threshold = 0.25), detected in at least 10% of cells in either group (min.pct = 0.1), were tested. All genes in the dataset were Bonferroni-adjusted for p-value. Genes with adjusted P < 0.05 were kept regardless of up- or down-regulation.

Bulk DEGs between tumor and normal samples were identified from TCGA-TNBC RNA-seq counts using limma-voom (v3.58.1)^31,32^ (|log2FC| > 1, BH-adjusted P < 0.05). Single-cell and bulk DEGs were intersected by gene symbol. These were the candidate genes for constructing a prognostic model.

### Cell-cell communication analysis

The log-normalized expression matrix was analyzed using CellChat (v2.2.0.9001)^24,33^ to infer cell-cell communication. UPS-high and UPS-low malignant cells, as described above, along with the identified TME cell types are supplied as two individual cell groups into one CellChat object, excluding normal-like epithelial cells. Protein-mediated interactions are included only from CellChatDB.human (secreted signaling, ECM-receptor and cell-cell contact). All analysis is performed using default settings. Calculations of communication probabilities use the “triMean” algorithm with no weighting for cell numbers (population size). Significance is determined through permutation (P < 0.05). A filtering step removes cell groups containing fewer than 10 cells. ComputeCommunProbPathway, aggregateNet and netAnalysis_computeCentrality functions were used to identify pathway-specific communication, aggregate networks and signaling roles respectively. For each UPS group, the number and intensity of interactions with the TME is summarized for outgoing and incoming signals individually. For pathway-specific information flow, this is represented as the sum of all communication probabilities. For ligand-receptor-level visualization, the six highest-ranked pathways (six for both directions, with the absolute value of the information flow difference between groups) were chosen.

### Construction, validation, and risk stratification of the UCPS

To construct the UCPS, gene candidates were chosen based on univariate Cox regression analysis demonstrating mRNA gene expression levels statistically correlated with overall survival (p < 0.05). The MIME framework (v0.0.0.9000) encompassing ten machine-learning algorithms (RSF, Elastic Net, StepCox, CoxBoost, plsRcox, SuperPC, GBM, SurvivalSVM, Ridge, and Lasso) was utilized for developing prognostic models. During training, K-fold cross-validation was used to systematically assess 117 model combinations. Model development was performed in the TCGA cohort using ten-fold cross-validation. To evaluate model robustness and external validity, the model was further tested in two independent cohorts (GSE58812, n = 107; GSE96058, n = 151). Predictive performance was evaluated using Harrell’s concordance index (C-index), in addition to the time-dependent receiver operating characteristic (ROC) curves at the 3-, and 5-year survival intervals. Optimization of hyperparameters was done using the internal grid-search of MIME. In each cohort, patients were divided into UCPS-high and UCPS-low groups at that cohort’s median UCPS score, and overall survival was compared between the groups with Kaplan-Meier curves and the log-rank test.

### Independent prognostic analysis and nomogram-based clinical evaluation

We assessed whether the UCPS score was an independent prognostic factor by fitting a multivariate Cox proportional hazards model using the TCGA training cohort (n = 187). Four patients did not have a valid AJCC stage, which left 183 patients with 25 deaths. We included age, tumor stage and the UCPS score as predictors. To maintain statistical power given the low number of events, we included stage (I-IV) as an ordinal variable. We created a nomogram using all three predictors that allowed us to estimate individual 3- and 5-year overall survival using the rms (v6.8.0)^34^ and regplot (v1.1)^35^ R packages. The Harrell’s C-index was calculated to evaluate the discriminative ability of our nomogram. To correct for overfitting, both the C-index and the calibration curves were estimated using 200 bootstrap resamples. Calibration curves were plotted comparing the predicted survival from the nomogram against actual observed survival from the Kaplan-Meier analysis at 3 and 5 years.

### Pathway and functional enrichment analysis

Log2(TPM + 1) expression values were used to compare UCPS-high and UCPS-low TCGA TNBC tumors. Duplicates of gene symbols were collapsed to the most variable copy^36^. Using the minimum-group-size principle of edgeR filterByExpr, genes with zero variance, or detected (expression > 0) in fewer than the samples in UCPS-low group were discarded^37^. The remaining genes were subjected to differential expression testing using limma-trend and robust empirical Bayes moderation^31,32,38^ and BH correction.

Genes were ranked according to the moderated t statistic for pre-ranked gene set enrichment analysis (GSEA)^39^ in clusterProfiler (v4.10.1)^40,41^, which implements the fgsea algorithm (v1.28.0)^42^ with eps = 0 and a fixed seed. We tested Hallmark^43^, Reactome^44^, KEGG legacy^45^, GO biological process^46^ and C6 oncogenic signature collections of MSigDB (v2026.1.Hs)^39^, accessed through msigdbr (v26.1.0) restricting the analysis to gene sets of 10-500 genes. P values were corrected within each collection, and FDR < 0.05 was taken as significant. Positive normalized enrichment score (NES) indicates enrichment in the UCPS-high group. Sets driven by the same genes are indicated by reporting the leading-edge overlap. Sets annotated ‘UPS related’ were chosen by name (ubiquitin, proteasome, deubiquitination, SUMOylation, neddylation, cullin or protein catabolic process) and retained their within-collection FDR. Analyses were performed in R (v4.3.3), and figures were created using ggplot2 (4.0.2)^47^.

### Immune microenvironment analysis

The ESTIMATE R package (v1.0.13)^48^ used the log2(TPM + 1) expression of the 187 TCGA tumors to compute stromal and immune scores. The CIBERSORTx (http://cibersortx.stanford.edu/)^49^ used to estimate the relative abundance of 22 immune cell types based on the LM22 signature matrix^50^. CIBERSORTx requires non-log values as input, thus we converted the expression values back to TPM to create the mixture file. The p-value threshold for samples included in the analysis was deconvolution p-value < 0.05. We also compared 16 immune checkpoint and co-stimulatory genes (*PDCD1*, *CD274*, *PDCD1LG2*, *CTLA4*, LAG3, *HAVCR2*, *TIGIT*, *BTLA*, *VSIR*, *IDO1*, *CD276*, *ICOS*, *CD27*, *CD28*, *TNFRSF9* and *TNFRSF18*) on the log2(TPM + 1) scale.

Differences between high- and low-risk groups were evaluated by the two-sided Wilcoxon rank-sum test. For p-values of the CIBERSORTx cell types and checkpoint genes, separate FDR adjustment was performed according to the BH method. Significance was defined as FDR < 0.05.

### Drug sensitivity prediction

The oncoPredict R package (v1.3.1)^51^ was used to predict drug response based on GDSC2 expression and drug response of 805 cell lines and 198 drugs as a training set. CalcPhenotype was used to build models according to the package vignette. The training and TCGA expression data were integrated using ComBat batch correction (batchCorrect = “eb”). The other parameters were kept at default. Predicted IC50 values were log-transformed; thus, lower values represent higher sensitivity. We compared differences in high- versus low-risk groups by the two-sided Wilcoxon rank-sum test and adjusted the P value among all 198 drugs using the BH method (q < 0.05). The top 10 drugs are presented. We also show the Spearman correlation of predicted ln (IC50) and risk score for the 10 most important drugs.

### Spatial transcriptomic validation cohort (GeoMX GSE295934)

We used a published GeoMx Digital Spatial Profiler dataset of 32 treatment-naive TNBC tumors (GSE295934). Patients are split into GPx (n = 17; overall survival > 15 years) and PPx (n = 15; death within 3 years of diagnosis). Each region of interest was subdivided into PanCK+ (tumor epithelium) and PanCK- (stroma) areas by pan-cytokeratin (PanCK) staining. ASPHD1, one of the six model genes, is missing from the authors’ filtered count matrix. We rebuilt the full gene-level matrix using the raw DCC files and the probe annotation (PKC) uploaded to GEO. The rebuilt counts matched those in the authors’ matrix for all 10,149 genes. Our analyses only use the authors’ quality-controlled segments (1,169 segments).

To match the GeomxTools (v3.5.0)^52^ pipeline and the original study, we normalized counts to the third quartile (Q3). We built the Q3 factors on the authors’ filtered gene list and applied them to all genes. For the risk score, we took the sum of the counts for all PanCK+ segments of a patient as a single pseudo-bulk profile, Q3-normalized and log2(x + 1)-transformed, as for the training data. Finally, we applied the locked six-gene model without refitting. Expression values were centered and scaled on the TCGA training means and standard deviations stored in the model prior to applying the coefficients, as for the bulk validation cohorts. A two-sided Wilcoxon rank-sum test was used to compare scores between outcome groups. The area under the ROC curve was used as an indicator of discrimination (with 95% confidence intervals based on DeLong’s method; pROC (v1.19.0.1))^53^. Direction (higher score in PPx) was predefined. Because absolute expression levels differ between platforms, performance was assessed only with rank-based measures, calibration was not evaluated, and high- and low-risk groups were defined by the median score within this cohort.

The composition of the stroma in terms of cell types was estimated using the safeTME reference matrix and SpatialDecon (v1.12.3)^54^. All segments combined were deconvolved with Q3-normalized data for linear-scale counts. Negative control probes were used to determine the background per segment. Weighting was performed based on raw count data. PanCK+ segments were provided as pure tumor to add tumor-specific expression profiles (10 clusters) to the reference to avoid assignment of signal from remaining cancer cells in stromal segments to immune or stromal cell types. Estimated percentages of each cell type out of the non-tumor cells per segment were averaged per patient for each PanCK- segment. Stromal immune fraction was predefined as the sum of the percentage of all immune cell types (macrophages, monocytes, mast cells, neutrophils, B cells, plasma cells, CD4+ and CD8+ T cells, regulatory T cells, NK cells, myeloid and plasmacytoid dendritic cells), i.e. all safeTME cell types excluding fibroblasts and endothelial cells. Associations with the tumor risk score were investigated by a Spearman correlation, while differences between risk groups were tested with a two-sided Wilcoxon rank-sum test. P < 0.05 was considered significant.

### Statistical analyses

Statistical analysis and plotting were performed using R (v4.3.3). The Wilcoxon rank-sum test was used to compare two groups, and the Kruskal-Wallis test was used to compare more than two groups. Correlations were evaluated using Spearman’s correlation coefficient. Survival analysis was performed using the survival (v3.8.6) and survminer (v0.5.2) packages. The log-rank test was applied to compare Kaplan-Meier curves, and univariate and multivariable Cox regression were used to obtain hazard ratios. C-indices and time-dependent ROC curves were calculated using Mime, and the confidence interval of AUC in the GeoMx cohort was obtained using pROC according to the DeLong method. The nomogram was constructed, and internal validation was performed using rms (200 bootstrap resamples). The meta package was used to calculate pooled hazard ratios based on fixed- and random-effects models. In cases of multiple testing, the BH method was used for the P value correction. In the case of single-cell differential expression, Bonferroni correction was used. All statistical tests were two-sided, and P < 0.05 or FDR < 0.05 after correction were considered statistically significant.

## Results

### Subclustering of epithelial cells reveals a UPS-high malignant subpopulation in TNBC

To study the cellular heterogeneity in the TNBC tumor microenvironment, single-cell RNA-seq data from six untreated TNBC patients (CID44041, CID4465, CID4495, CID44971, CID44991, CID4515) were downloaded from GSE176078 and combined in a single analysis. Quality filter metrics (nFeature_RNA > 200, nCount_RNA > 500, percent.mito < 20) were applied. Per-sample distributions of detected genes, total UMI counts, and mitochondrial content confirmed retention of high-quality cells across all six donors (Fig. 1A).

**Fig. 1.**
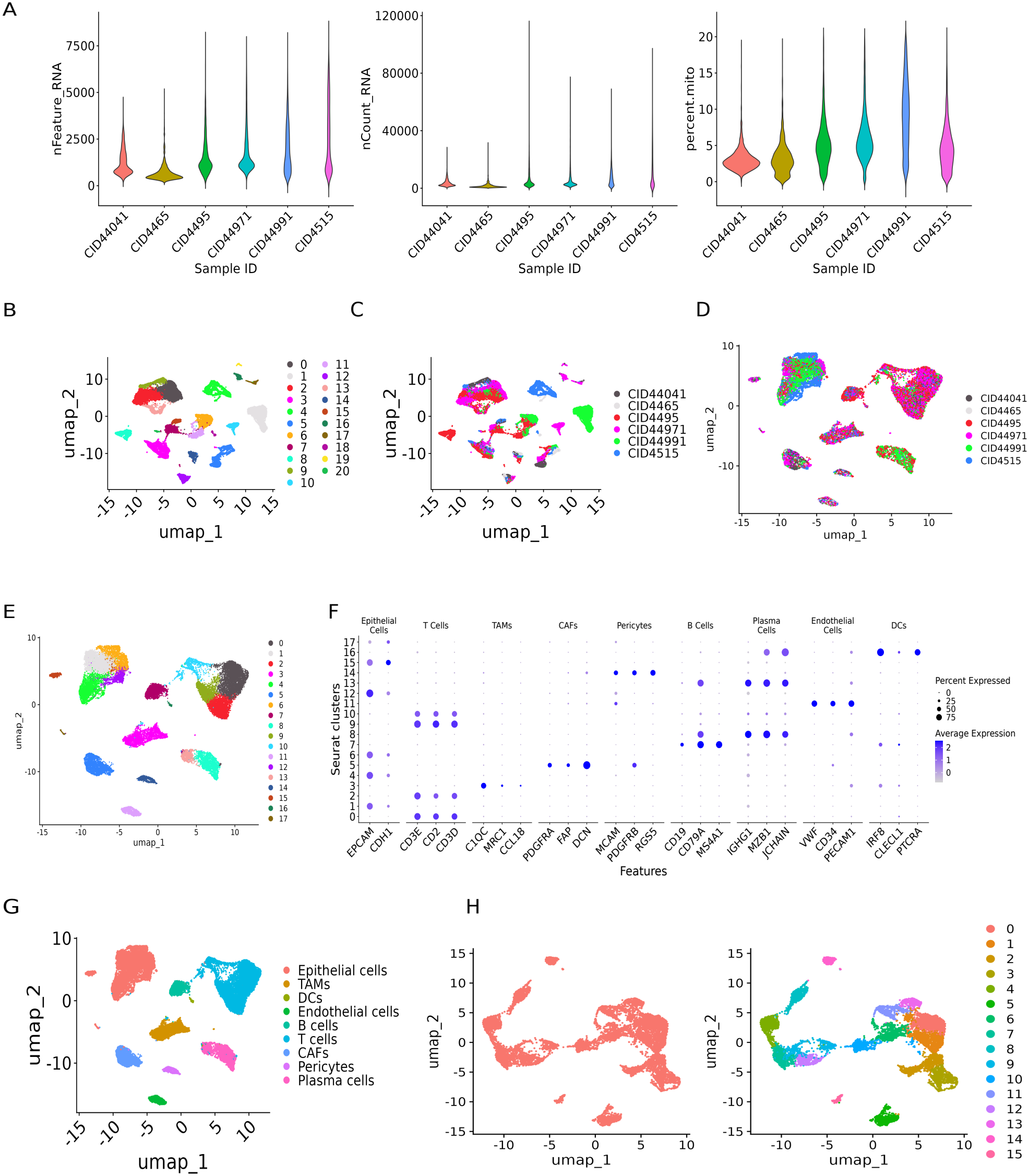
Single-cell landscape of the TNBC tumor microenvironment. (A) Violin plots of per-cell quality metrics for the six treatment-naive TNBC samples from GSE176078 after filtering (nFeature_RNA > 200, nCount_RNA > 500, percent.mito < 20). Number of detected genes (nFeature_RNA), total UMI counts (nCount_RNA) and the percentage of mitochondrial reads (percent.mito). UMAP of the merged dataset before batch correction, colored by seurat cluster (B) and by sample (C). Most clusters are dominated by cells from a single patient. (D) UMAP after Harmony integration colored by sample. Cells from all six donors now intermix within clusters. (E) Harmony-integrated UMAP showing 18 clusters (0-17) at resolution 0.5. (F) Dot plot of canonical markers across the 18 clusters. Dot size is the percentage of cells in the cluster expressing the gene, and color is the scaled average expression. (G) UMAP colored by annotated cell type, showing nine major populations: epithelial cells, T cells, B cells, plasma cells, TAMs, DCs, CAFs, pericytes and endothelial cells. (H) Epithelial cells taken from the integrated object (left) and re-clustered into 16 subclusters (0-15) (right). TAMs, tumor-associated macrophages; CAFs, cancer-associated fibroblasts; DCs, dendritic cells; UMAP, uniform manifold approximation and projection.

Initial dimensionality reduction and clustering of the merged dataset (Fig. 1B) identified significant patient-driven separation due to the high levels of inter-patient batch effects (Fig. 1C). To address the pressing biological rather than the technical structure issue, batch effects at the sample level were adjusted. Application of batch effect adjustment revealed the following: (i) cells from all six donors were intermingled within the clusters (Fig. 1D); (ii) which led to a thorough separation of cells into 18 different transcriptionally distinct clusters (Fig. 1E).

Major cell types were manually annotated based on the expression of canonical markers (Fig. 1F). For example, epithelial cells were marked with *EPCAM* and *CDH1*, while T cells were marked with *CD3E*, *CD2*, and *CD3D*. Tumor-associated macrophages (TAMs) were recognized with markers such as *C1QC*, *MRC1*, and *CCL18*, as cancer-associated fibroblasts (CAFs) were recognized with PDGFRA, FAP, and DCN. Pericytes were recognized with *MCAM*, *PDGFRB*, and *RGS5*, and with markers such as *CD19*, *CD79A*, and *MS4A1*, for B cells and plasma cells. Endothelial cells were recognized with *VWF*, *CD34*, and *PECAM1*, and Dendritic Cells (DC) were recognized with *IRF8*, *CLECL1*, and *PTCRA*. Mapping these cell types on the Harmony-corrected UMAP, turned the TNBC tumor microenvironment into 9 main cell types: epithelial cells, T cells, B cells, & plasma cells, TAMs, DCs, CAFs, pericytes, and endothelial cells (Fig. 1G), consistent with the expected cellular composition of the breast tumor ecosystem.

### Epithelial cell clustering and UPS activity scoring

We extracted 9,332 epithelial cells from the six TNBC tumors and reclustered them on Harmony-corrected PCs. This resulted in 16 clusters at resolution 0.5 (Fig. 1H). We used AUCell to assign all epithelial cells to the 802-gene UPS set activity (Supplementary Table S1; Fig. 2A).

**Fig. 2.**
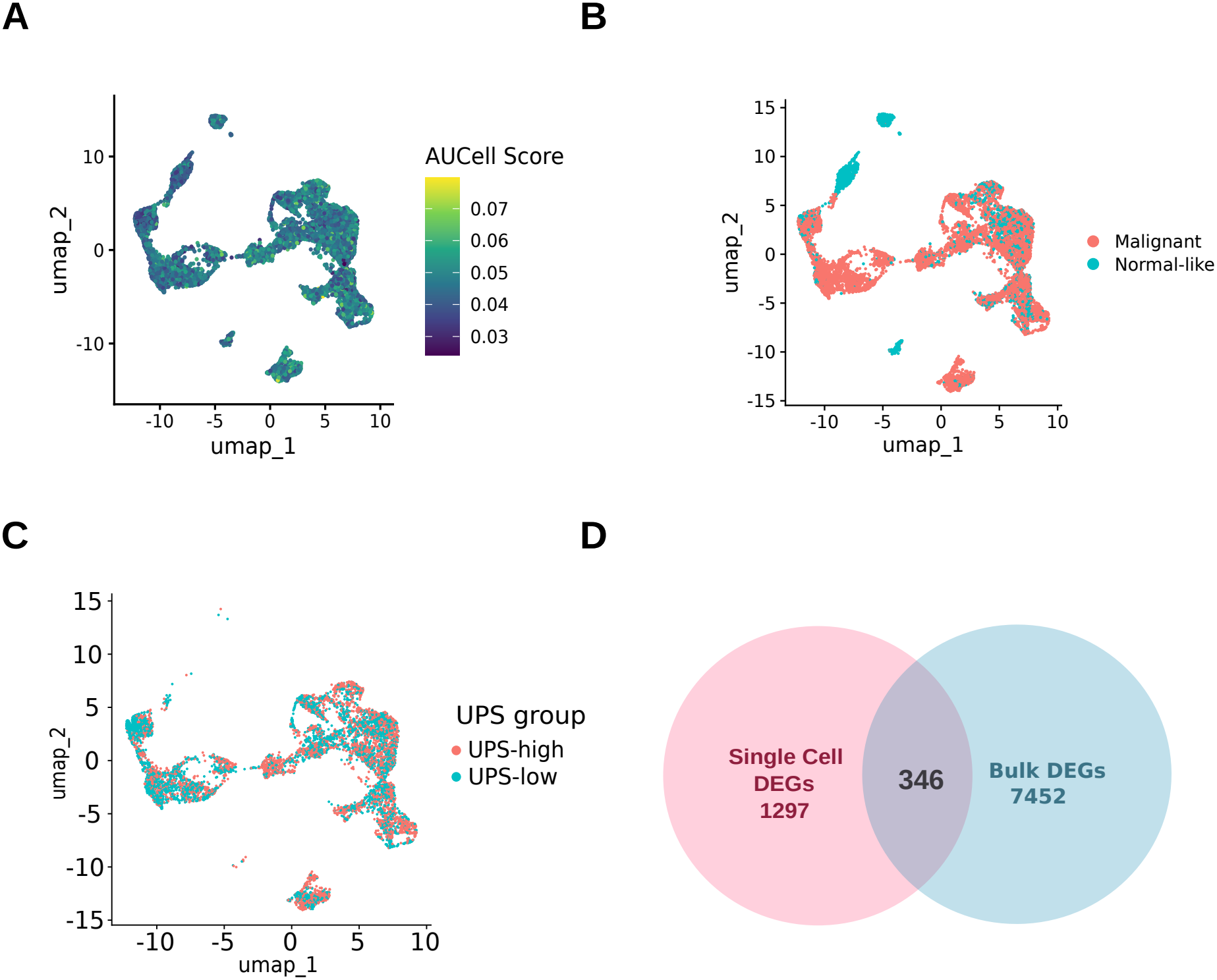
UPS activity scoring, malignant cell identification and candidate gene selection in TNBC epithelial cells. (A) UMAP of 9,332 epithelial cells from six TNBC tumours coloured by UPS AUCell score. (B) The 9,307 epithelial cells with an inferCNV call, coloured by classification (malignant or normal-like). (C) Malignant cells (n = 7,029) split at the median AUCell score (0.0471) into UPS-high (n = 3,514) and UPS-low (n = 3,515) groups. (D) Overlap between DEGs from UPS-high versus UPS-low malignant cells and bulk DEGs from 187 TCGA-TNBC tumours versus normal breast tissue. Numbers show the total size of each set; 346 genes are shared.

We ran inferCNV independently for each tumor using the tumor’s non-epithelial cells as reference (Supplementary Fig. S1). Using the reference-anchored threshold, 7,029 of 9,307 classified epithelial cells (75.5%) were malignant and 2,278 were normal-like (Fig. 2B). Amongst tumors containing malignant cells, the proportion of malignant cells ranged from 52.4% in CID44971 to 88.8% in CID4515. Within CID44041 (n = 151 epithelial cells), we observed shared copy-number gains amongst a subset of epithelial cells. However, none exceeded the reference-anchored threshold. CID44041’s threshold fell within the range of the other tumors, whilst its median epithelial CNV signal was the lowest of the six (Supplementary Table S2). We removed CID44041 from subsequent analyses to ensure the same threshold was applied across all tumors.

Normal-like cells formed three small clusters segregated from the main epithelial cluster on the UMAP (cluster 8, 14, 15), and other cells were interspersed between malignant cells within the larger clusters. The smaller, distinct clusters reflect non-transformed breast epithelium co-sampled with the tumor. Most of the remaining clusters contained malignant cells.

### UPS stratification of malignant cells

The UPS AUCell scores varied considerably among the 7,029 malignant cells (range: 0.0256- 0.0797; median: 0.0471). A median split of malignant cells identified 3,514 UPS-high and 3,515 UPS-low cells that were mixed in the embedding (Fig. 2C). We found no evidence for a distinct cluster enriched for high UPS activity. Each group included cells from all five tumors; however, the proportion of UPS-high cells differed between tumors (e.g., 35.2% in CID4515 and 80.3% in CID4465) (Table 1).

**Table 1.** CNV-confirmed malignant cells per patient and UPS group.

| **Patient** | **UPS-high** | **UPS-low** | **Total** |
|---|---|---|---|
| CID4465 | 94 | 23 | 117 |
| CID4495 | 465 | 397 | 862 |
| CID44971 | 526 | 327 | 853 |
| CID44991 | 1752 | 1521 | 3273 |
| CID4515 | 677 | 1247 | 1924 |
| **Total** | 3514 | 3515 | 7029 |

### Integration of single-cell and bulk transcriptomics identifies candidate prognostic genes of the UPS-high subpopulation

The Wilcoxon comparison revealed 1,297 DEGs between UPS-high and UPS-low malignant cell (Supplementary Table S3). The bulk comparison between 187 TNBC TCGA tumors and solid tissue normal samples yielded 7452 DEGs (Supplementary Table S4). We aimed to identify possible genes showing specific transcription to the UPS-high malignant subpopulation and showing consistent changes on the bulk-tissue level. For this purpose, we overlapped marker genes of the UPS-high epithelial cluster with the bulk TNBC vs. normal differential expressed genes (DEGs). The two sets shared 346 genes (Fig. 2D), which served as a pool of candidates for prognostic model construction (Supplementary Table S5).

### Cell chat analysis

We determined the ligand-receptor signaling between UPS-High and UPS-Low malignant cells and eight TME cell types. Both groups emitted signals to all eight TME cell types. UPS-High cells exhibited slightly fewer significant interactions as senders (77 vs 84) and as receivers (145 vs 170). Their outgoing strength was stronger (3.37 vs 3.12) but their incoming strength weaker (2.36 vs 2.56) (Fig 3A; Fig 3B; Supplementary Fig. 2A). Among all cell groups, CAFs were the most potent senders and T cells, TAMs and DCs the main receivers. Both malignant groups employed epithelial contacts (CLDN, DESMOSOME and CDH) for sending and receiving signals to each other, which no TME population utilized (Supplementary Fig. 2B). Major shared outgoing pathways included (Fig 3C) flow of MIF, CypA, APP and MK that was higher from UPS-High cells, whereas flow of MHC-II (0.136 vs 0.068) and MHC-I (0.283 vs 0.239) was higher from UPS-Low cells (Supplementary Table S6). Incoming flow was mostly COLLAGEN, with higher levels reaching UPS-Low cells (COLLAGEN 0.946 vs 0.817; Fig 3D).

**Fig. 3.**
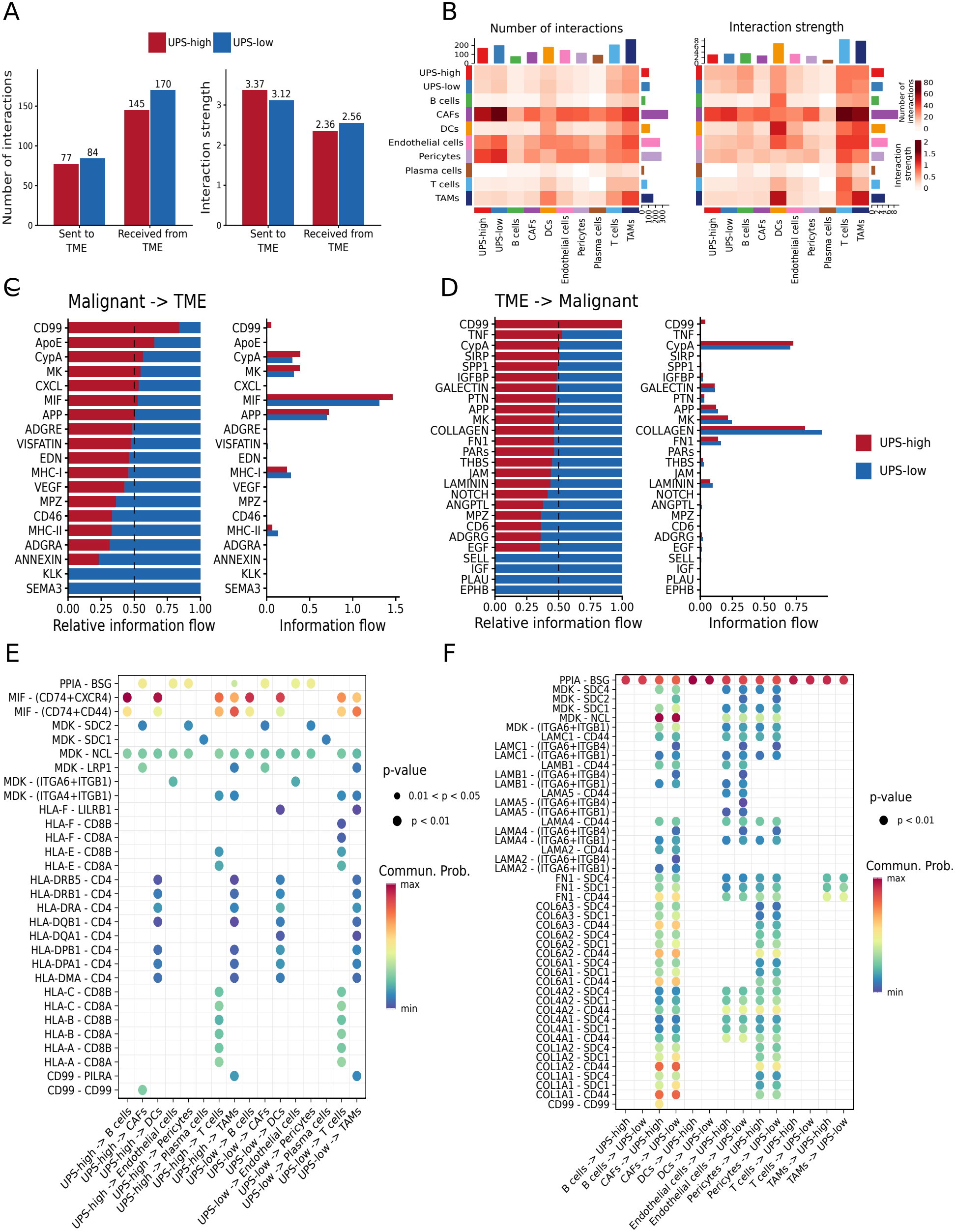
Cell-cell communication between UPS-high and UPS-low malignant cells and the tumor microenvironment. Ligand-receptor interactions between the two malignant cell groups and eight TME cell types were inferred using CellChat v2. (A) Number (left) and strength (right) of significant interactions that UPS-high and UPS-low cells sent to TME cells and received from them. Interaction strength is the summed communication probability. (B) Heatmaps of the number (left) and strength (right) of interactions among all cell groups. Rows are senders and columns are receivers. The bars on top show each group’s total incoming signal, and the bars on the right show its total outgoing signal. (C, D) Signalling pathways ranked by information flow for malignant to TME (C) and TME to malignant (D) communication. The left plot in each panel shows the relative contribution of UPS-high and UPS-low cells, and the dashed line at 0.5 marks equal contribution. The right plot shows absolute information flow, which is the communication probability summed over all sender-receiver pairs in that direction. (E) Significant ligand-receptor pairs sent from UPS-high and UPS-low cells to TME cell types, for the CypA, MIF, MK, MHC-I, MHC-II and CD99 pathways. (F) Significant ligand-receptor pairs received by UPS-high and UPS-low cells from TME cell types, for the CypA, MK, LAMININ, FN1, COLLAGEN and CD99 pathways. In E and F, dot color shows communication probability and dot size shows the permutation-test p-value. Only pairs with p < 0.05 are plotted. TME, tumor microenvironment; TAMs, tumor-associated macrophages; DCs, dendritic cells.

At the ligand-receptor level, MIF sent the strongest signal to B cells, DCs, T cells and TAMs by both groups. PPIA-BSG was secreted towards endothelial cells, CAFs and pericytes by both groups; however, it reached TAMs solely from UPS-High cells. MDK-NCL connected malignant cells to almost all TME cell types (Fig 3E; Supplementary Table S7a). Both groups showed HLA-A, -B, -C and -E for CD8A and CD8B on T cells, as well as HLA class II molecules to CD4 on DCs and TAMs. The MHC difference derived from HLA-F (with LILRB1 on DCs and TAMs, and with CD8A and CD8B on T cells) and HLA-DQA1-CD4 pairs only predicted for UPS-Low cells. Both cell types communicated with endothelial cells via VEGFA-VEGFR1 and VEGFA-VEGFR2, and there were few pairs specific to UPS-Low cells that involved low flow, such as SEMA3C-PLXND1 to endothelial cells and KLK6-F2R to CAFs (Supplementary Fig. 2C).

The incoming collagen primarily came from CAFs (COL1A1-CD44, COL1A2-CD44 and MDK-NCL), with other pairs connecting to CD44, SDC1 and SDC4 receptors on CAFs, pericytes and endothelial cells (COL4A1, COL4A2 and FN1). Laminin-integrin α6β4 (ITGA6+ITGB4) and MDK-SDC2 pairs from these stromal cells are specific to UPS-Low cells, and only UPS-High cells had a CD99-CD99 interaction with CAFs (Fig 3F; Supplementary Table S7b; all received pairs in Supplementary Fig. 2D). Thus, UPS-High cells sent stronger MIF, CypA and MK signals, whereas UPS-Low cells showed more antigen-presentation interactions and received more extracellular-matrix input from the stroma.

### Construction and multi-cohort validation of the UCPS in TNBC

Univariate Cox regression in the TCGA cohort identified 21 of the 346 candidate genes as significantly associated with overall survival (P < 0.05): *TAGLN2*, *EMP1*, *PSMD4*, *PUF60*, *KRT16*, *ASPHD1*, *MIA*, *RARRES1*, *EFNA3*, *HAGHL*, *ERI3*, *EIF5A*, *PNPLA2*, *CHRM3*, *VGF*, *EXOSC4*, *NFE2L3*, *LAMTOR2*, *PSMB4*, *HELLS* and *FARSA*. These genes were thus kept as candidate predictors for the purpose of the development of the model. With the TCGA cohort as the training dataset, we assessed 117 combinations of machine-learning algorithms within the MIME framework (Fig. 4A). Among these models, RSF + CoxBoost had the highest mean concordance indices (C-indices) of 0.625 across validation cohorts with a C-index of 0.77 in the training cohort.

**Fig. 4.**
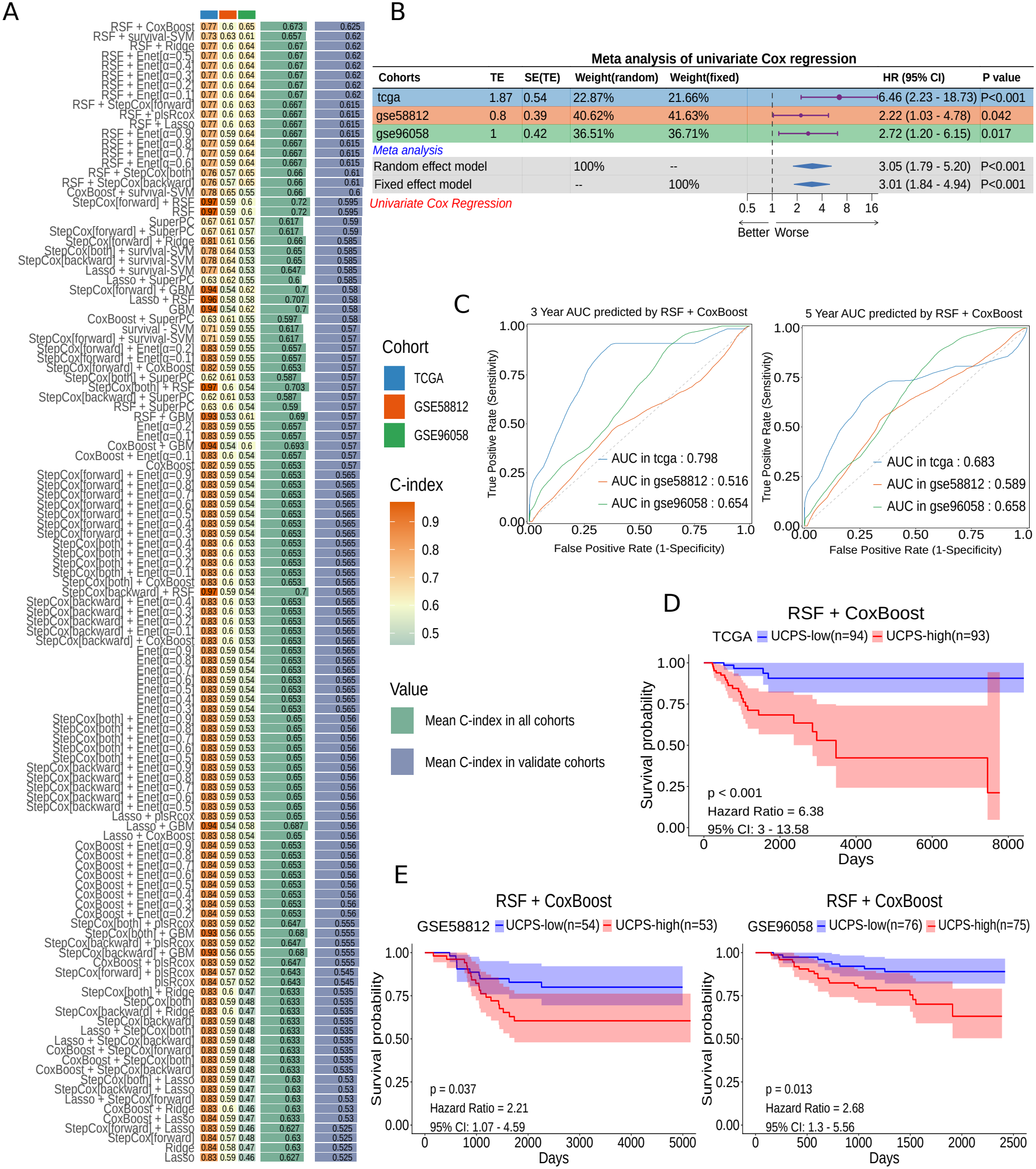
Construction and validation of the UCPS prognostic model. (A) C-index of 117 machine-learning algorithm combinations built in the MIME framework. TCGA (n = 187) was the training cohort, and GSE58812 and GSE96058 were the validation cohorts. Models are ranked by mean C-index across the validation cohorts. The heatmap shows the C-index in each cohort. Bars show the mean C-index across all cohorts (green) and across the validation cohorts (purple). (B) Univariate Cox regression of the UCPS risk group in each cohort, pooled by random- and fixed-effect meta-analysis. TE, log hazard ratio; SE(TE), standard error of TE; HR, hazard ratio; CI, confidence interval. (C) Time-dependent ROC curves for 3-year (left) and 5-year (right) overall survival predicted by the RSF + CoxBoost model in TCGA, GSE58812 and GSE96058. (D, E) Kaplan-Meier curves of overall survival in UCPS-high and UCPS-low patients, split at the median risk score, in TCGA (D; n = 187), GSE58812 (E, left; n = 107) and GSE96058 (E, right; n = 151).

Meta-analysis of univariate Cox results further confirmed the consistency of hazard ratios across cohorts (Fig 4B). Using both the random and the fixed effect models, hazard ratios for random effect model HR = 3.05 (95% CI 1.79 - 5.20, p < 0.001) and for fixed effect model HR = 3.01 (95% CI 1.84-4.94, p < 0.001) showed significant values predicted.

The final model was a CoxBoost model on six RSF-selected genes, so the risk score is a linear combination of their expression: Risk score = -0.4823 × *HELLS* + 0.1275 × *PUF60* + 0.2826 × *ASPHD1* + 0.0958 × *KRT16* + 0.3085 × *EXOSC4* - 0.2744 × *RARRES1* - 0.7571, where gene values are log2(TPM + 1) and the constant centres each gene at its TCGA training mean. Full-precision coefficients, training means and standard deviations are given in Supplementary Table S8. The same formula is implemented in a web application (https://project.iith.ac.in/cgntlab/TNBC_risk_calculator/).

A time-dependent ROC curve analysis was done in both the training and validation cohorts for testing the level of prognostic capability of the risk score. In the TCGA training cohort, the AUC for the curves predicting 3-, and 5-year overall survival were 0.798, and 0.683, respectively. Time-dependent ROC curves for 3- and 5-year survival yielded AUCs of 0.654 and 0.658 in GSE96058, and 0.516 and 0.589 in GSE58812 (Fig. 4C). These results show that the risk score discrimination was strongest in TCGA, moderate in GSE96058 and weak in GSE58812, although risk-group separation was significant in all three cohorts.

Patients were stratified into UCPS-high (high-risk) and UCPS-low (low-risk) groups based on their UCPS score and the median UCPS score. Upon conducting the Kaplan-Meier analysis, the survival rate was shown to be significantly lower for the UCPS-high group across training (Fig. 4D) and validation (Fig. 4F) cohorts, indicating the robustness of the model for TNBC prognostication.

### Validation in tumour epithelium of an independent spatial cohort

The bulk cohorts score each tumour as a whole, so malignant cells are mixed with stroma and immune cells. Given that the signature was derived from malignant cells, we wanted to examine whether it retains prognostic value if it is measured only in tumor epithelium. We examined this by using an independent GeoMx cohort of 32 treatment-naive TNBC tumors from patients at the two extremes of the outcome spectrum, 17 who survived > 15 years and 15 who died within 3 years of diagnosis (GSE295934). The score calculated from the tumor (PanCK+) compartment distinguished these two patient populations (median -0.31 vs -0.60; Fig. 5A). This score also differentiated them with an AUC of 0.70 (95% CI 0.52-0.89; Fig. 5B), with the difference being borderline significant (rank-sum p = 0.053). This is reported as an AUC because the patient cohort is divided into two groups according to their outcome. Patient-level scores are provided in Supplementary Table S9.

**Fig. 5.**
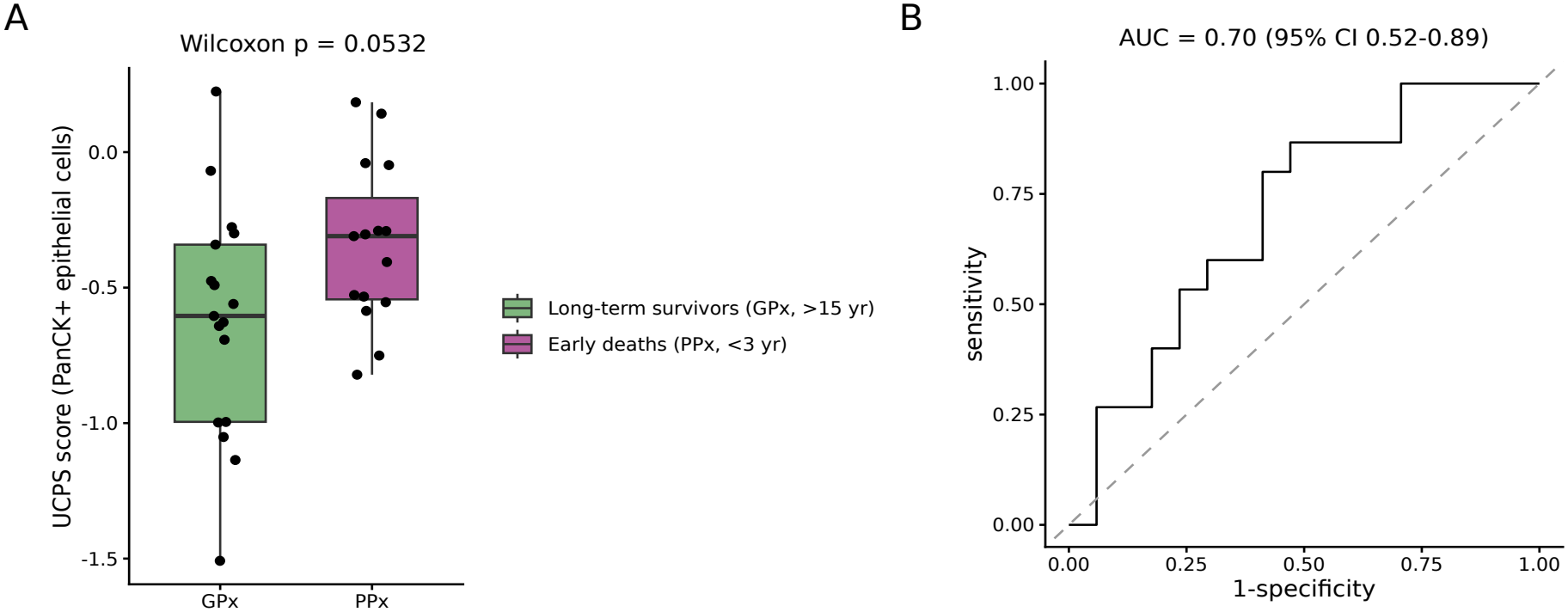
Validation of the UCPS score in tumor epithelium of an independent spatial cohort. (A) UCPS score in PanCK+ tumor epithelium of the GSE295934 GeoMx cohort. Comparison between long-term survivors (GPx, overall survival > 15 years; n = 17) and early deaths (PPx, death within 3 years of diagnosis; n = 15). The scores are based on the locked six-gene model applied to per-patient pseudo-bulk profiles of all PanCK+ segments (Q3-normalized, log2-transformed, and centered and scaled with the TCGA training means and SDs). Each point is one patient. The boxes show the median and interquartile range, and the whiskers extend to the most extreme values within 1.5 × IQR. The P value is from a two-sided Wilcoxon rank-sum test. (B) ROC curve for distinguishing early deaths from long-term survivors by the UCPS score. The area under the curve (AUC) and its 95% CI are shown (DeLong’s method). The dashed line shows the random guess (AUC = 0.5).

### Prognostic independence of the risk score and nomogram performance

In multivariate Cox regression, tumor stage (HR = 3.07, 95% CI 1.742-5.43, p < 0.001) and the UCPS score (HR = 2.42, 95% CI 1.628-3.59, p < 0.001) were still independent prognostic factors for overall survival, but age was not (HR = 1.01, 95% CI 0.982-1.05, p = 0.41) (Fig. 6A). The three factors were combined to develop a nomogram to predict 3- and 5-year overall survival (Fig. 6B). The apparent C-index was 0.83 (95% CI 0.74-0.92), and the adjusted C-index after bootstrap correction was 0.807 (95% CI 0.72-0.90). Bootstrap-corrected prediction of 3- and 5-year survival is well consistent with actual survival. All patient groups showed 95% CIs containing the line of perfect calibration (Fig. 6C).

**Fig. 6.**
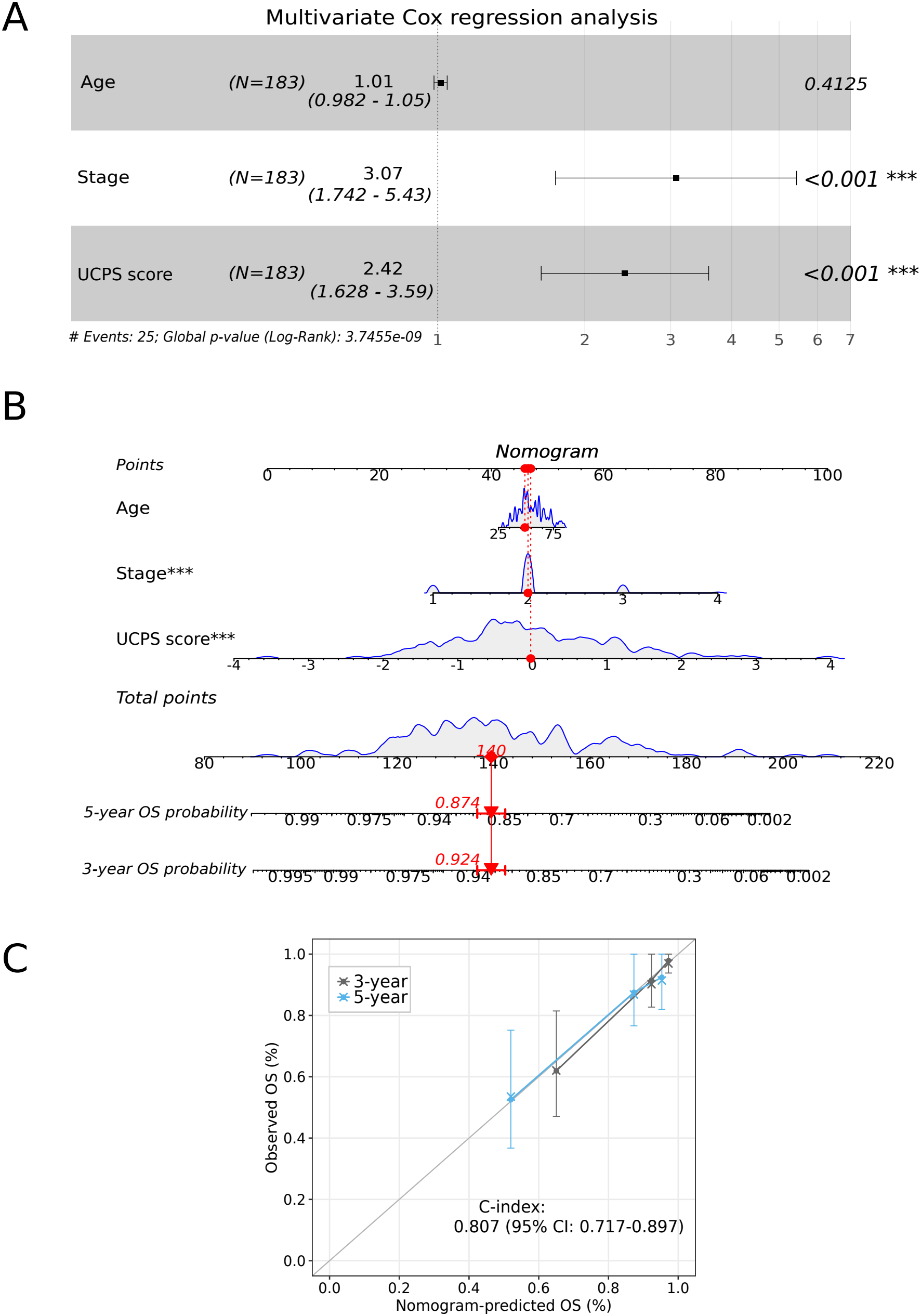
Prognostic independence of the UCPS score and nomogram for overall survival. (A) Multivariate Cox regression of age, tumor stage and the UCPS score in TCGA (n = 183; 25 events). Squares show hazard ratios and bars show 95% CIs. (B) Nomogram predicting 3- and 5-year overall survival from age, stage and the UCPS score. Red points show one example patient. (C) Calibration curves for 3-year (grey) and 5-year (blue) overall survival. Error bars show 95% CIs of the observed Kaplan-Meier estimates, and X marks show bootstrap-corrected estimates (B = 200). The diagonal marks perfect calibration. The bootstrap-corrected C-index is shown.

### Pathway enrichment

To examine the molecular basis for the UCPS risk groups, we performed differential expression and GSEA analyses. Among 28,744 genes, 4,382 were differentially expressed between UCPS-high and UCPS-low tumors (FDR < 0.05; Supplementary Table S10). Five MSigDB collections yielded 28 Hallmark, 244 Reactome, 15 KEGG, 404 GO:BP and 57 C6 gene sets that were significantly enriched (FDR < 0.05; Fig. 7A).

**Fig. 7.**
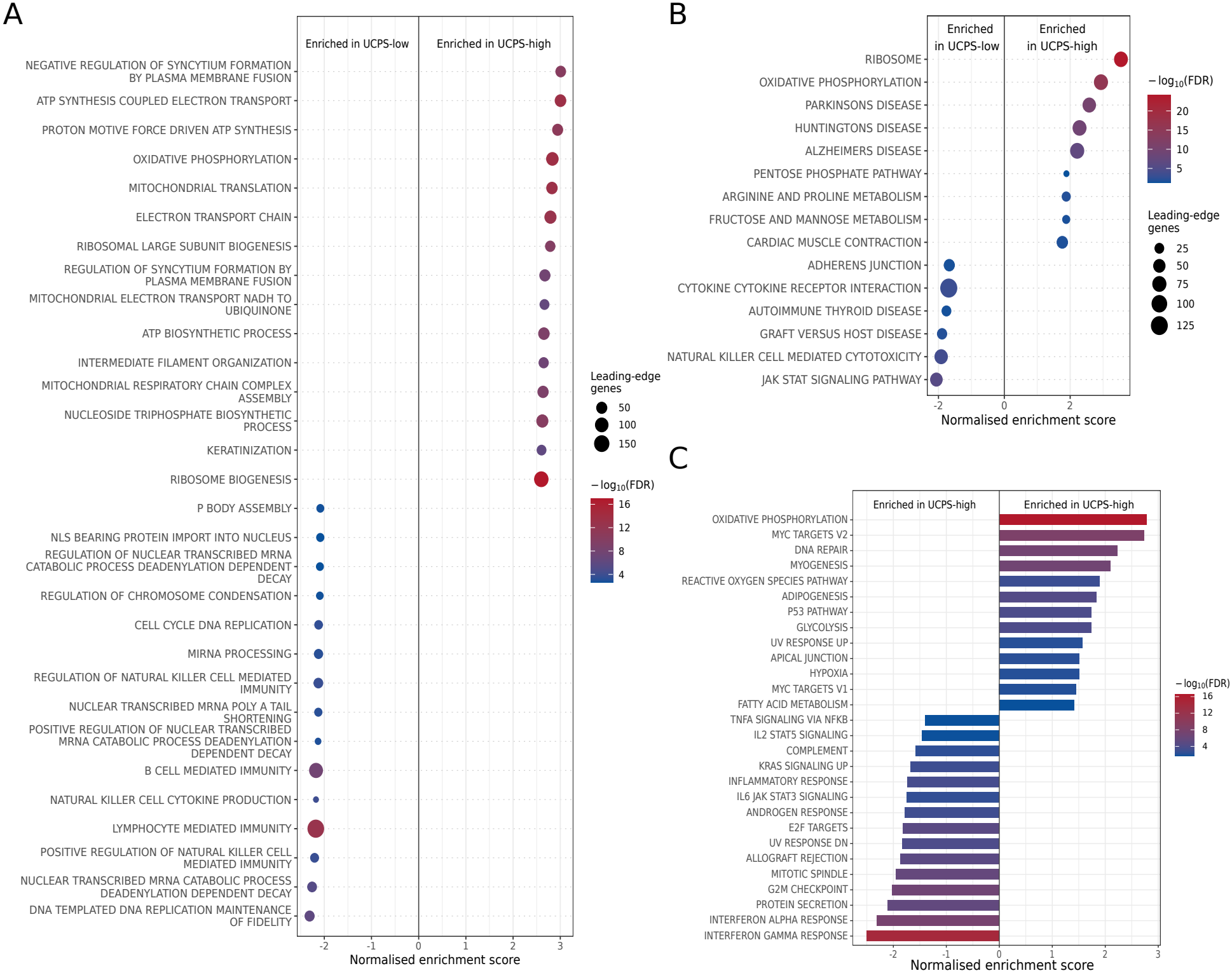
Pathways enriched in UCPS-high and UCPS-low tumours. Pre-ranked GSEA of 28,744 genes ranked by the limma moderated t statistic between UCPS-high (n = 93) and UCPS-low (n = 94) TCGA TNBC tumors. (A) GO biological process: The 15 gene sets with the largest absolute NES in each direction out of the 404 gene sets with FDR < 0.05. (B) KEGG: All 15 gene sets with FDR < 0.05. (C) Hallmark: All 28 gene sets with FDR < 0.05. Gene sets are ordered by NES. A positive NES indicates enrichment in the UCPS-high group, and a negative NES indicates enrichment in the UCPS-low group. Dot size in A and B indicates the number of leading-edge genes. Color in all panels is -log10(FDR). GO:BP, Gene Ontology biological process; NES, normalized enrichment score.

The UCPS-high group had features of protein synthesis and mitochondrial metabolism. The top four leading-edge gene sets in this group were translation elongation, ribosome, oxidative phosphorylation (OXPHOS) and MYC target genes (NES > 2.5, FDR < 0.001; Fig. 7B and 7C; Supplementary Fig. 3A). The KEGG Parkinson’s, Huntington’s and Alzheimer’s disease and cardiac muscle contraction pathways were also enriched (Fig. 7B), although they shared 50% to 89% of their leading-edge genes with KEGG OXPHOS and therefore represent the same mitochondrial signal. The C6 collection revealed that MYC, SRC and EIF4E activation signatures were enriched in the UCPS-high group and the reverse EIF4E_DN signature in the UCPS-low group (Supplementary Fig. 3B).

The gene sets enriched in the UCPS-low group are primarily related to the immune system. The top two leading-edge gene sets in this group were the interferon-γ response (NES = -2.51, FDR < 0.001; Fig. 7C) and natural killer cell-mediated cytotoxicity (Fig. 7B), followed by T cell receptor signaling and IL-6/JAK-STAT signaling. Other immune-related gene sets were enriched, including those associated with Fc receptors, B cell receptors and complement pathways (Supplementary Fig. 3A), which primarily reflected the presence of immunoglobulin genes in their leading edges. The cell cycle and homologous recombination sets, such as the G2/M checkpoint (Fig. 7C), leaned towards the UCPS-low group, but not in all collections.

Because UCPS was derived from UPS-high malignant cells, we next examined the 88 UPS-related gene sets among those tested (Supplementary Table S11). Eighteen were significant (FDR < 0.05), seven in the UCPS-high group and eleven in the UCPS-low group, and the two groups differed by function. UCPS-high gene sets were focused on the proteasome. These included proteasome assembly (NES = 1.91, FDR = 0.008) and the proteasomal degradation of cyclin D, CDC25A and PD-L1, driven by a common core of 15 proteasome subunit genes. UCPS-low gene sets were related to SUMOylation (NES = -1.96, FDR < 0.001), deubiquitination and protein polyubiquitination, with nucleoporins making up most of the SUMOylation signal. Other broad UPS gene sets (e.g., proteasome-mediated ubiquitin-dependent protein catabolism) showed no difference between the groups.

### Immune composition and checkpoint expression by risk group

We first investigated differences in overall stromal and immune content between risk groups in TCGA using ESTIMATE. StromalScore, ImmuneScore and ESTIMATEScore were not significantly different between high- and low-risk tumors (Wilcoxon rank-sum test; p = 0.15, 0.20 and 0.17, respectively; Supplementary Fig. 4A).

The relative proportion of immune cell types estimated using CIBERSORTx and the LM22 signature matrix differed significantly. We deconvolved all 187 tumors, which passed the deconvolution significance threshold (CIBERSORT p < 0.05), with 93 high-risk and 94 low-risk samples. There were seven out of 22 cell types that varied between the two groups following BH correction (FDR < 0.05; Fig. 8A). The greatest difference was seen in regulatory T cells (FDR < 0.0001), and they, along with M0 macrophages, comprised a higher proportion of the immune infiltrate in UCPS-high tumors. The M1 macrophage fraction and resting and activated memory CD4+ T cells were larger in UCPS-low tumors. There were other cell types whose fractional estimates passed the FDR threshold, including memory B cells and γδ T cells; however, these cell types accounted for almost no fraction in most of the samples from both groups. Total immune content was therefore similar between UCPS groups, while the relative make-up of the infiltrate was not. But the relative proportions of immune cell types differed.

**Fig. 8.**
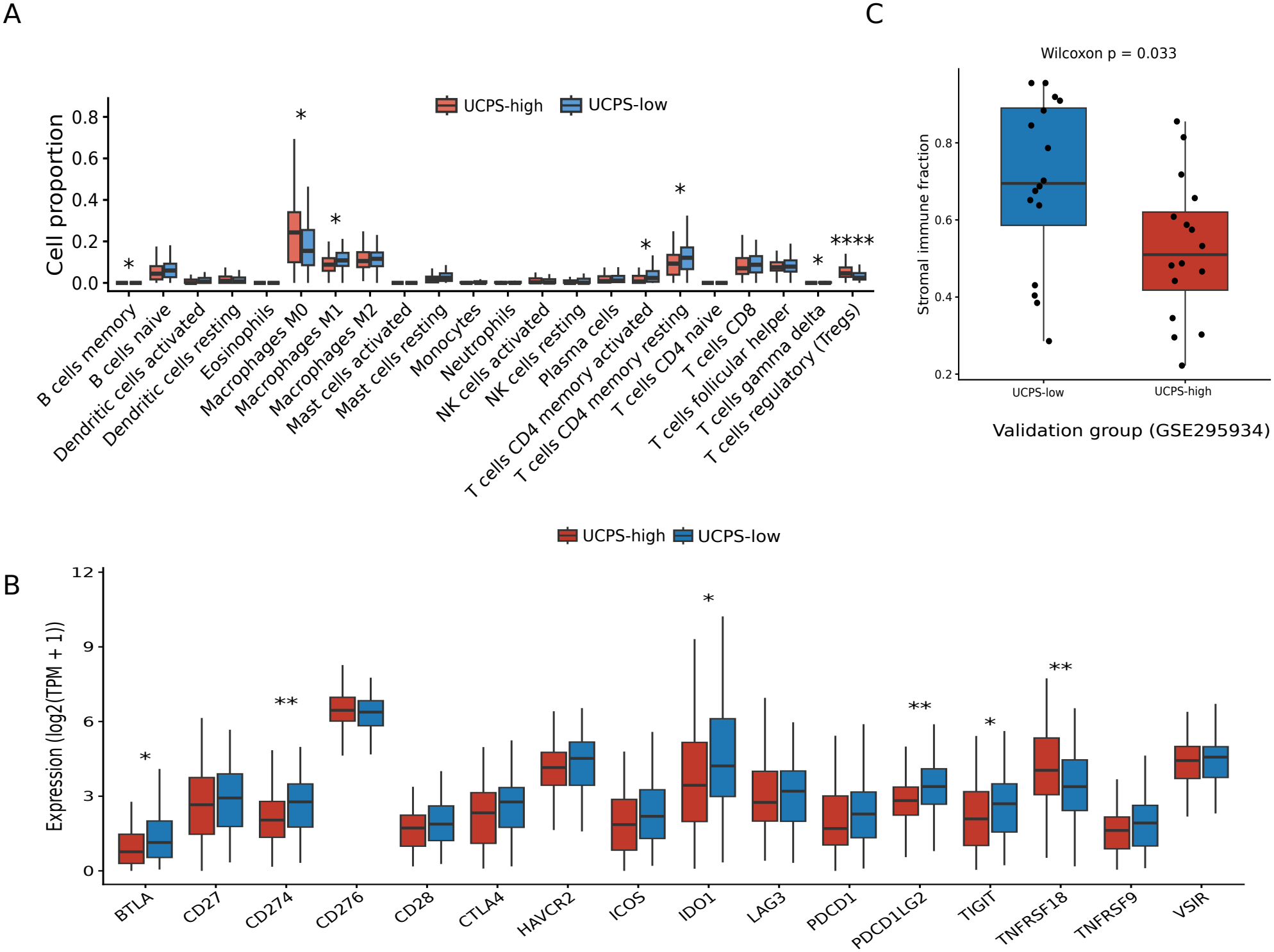
Immune composition and checkpoint expression in UCPS-high and UCPS-low tumours. (A) Relative proportions of 22 immune cell types in TCGA TNBC tumors (UCPS-high, n = 93; UCPS-low, n = 94), estimated with CIBERSORTx and the LM22 signature matrix. (B) Expression of 16 immune checkpoint and co-stimulatory genes (log2(TPM + 1)) in the same groups. (C) Immune fraction of the PanCK- compartment in the GSE295934 GeoMx cohort, in patients split at the median tumor (PanCK+) UCPS score (n = 16 per group). The immune fraction is the summed proportion of immune cell types among non-tumor cells, estimated with SpatialDecon and averaged per patient. Each point is one patient. Boxes show the median and interquartile range, and whiskers extend to 1.5 × IQR. In A and B, groups were compared with [two-sided Wilcoxon rank-sum tests] with Benjamini-Hochberg correction (*FDR < 0.05, **FDR < 0.01, ****FDR < 0.0001). In C, the P value is from a two-sided Wilcoxon rank-sum test.

Out of 16 immune checkpoint and co-stimulatory genes examined, six passed the BH correction (Fig. 8B). Five were upregulated in low-risk tumors: *PDCD1LG2* (FDR = 0.0064), *CD274* (FDR = 0.0097) and *BTLA*, *IDO1* and *TIGIT* (FDR = 0.020 each). *TNFRSF18* was highly expressed in UCPS-high tumors (FDR = 0.0073). Only *ICOS* (p = 0.034) and *CTLA4* (p = 0.045) had nominal significance, and none of the others were differentially expressed, including *PDCD1*, *LAG3* and *HAVCR2*.

The bulk profile averages all tissues, so ESTIMATE will miss differences that occur only in the tissue adjacent to the tumor cells. In the GeoMx dataset we could examine the PanCK-compartment separately, which contained both the tumor epithelium and the non-epithelial tissue around it. We performed a deconvolution to estimate the relative abundance of the major cell types. We found that tumor epithelium derived from samples with higher UCPS scores had a lower immune fraction in the PanCK- compartment (Spearman ρ = -0.37, p = 0.037; Supplementary Fig. 4B). Separating patients into UCPS-low versus UCPS-high groups based on the median risk score revealed that the immune fraction of the PanCK-compartment was lower in UCPS-high than in UCPS-low patients (median 0.51 vs 0.69; Wilcoxon p = 0.033; Fig. 8C). See Supplementary Table S9 for per-patient stromal composition.

### Predicted drug sensitivity

Prediction of drug response for 198 GDSC2 drugs in 187 TCGA patients (94 UCPS-low, 93 UCPS-high) was made. Of the total, 59 drugs were different between the two risk groups (P < 0.05). Twenty-six of these remained significant after BH correction (q < 0.05; Supplementary Table S12). Most of the drugs have a higher predicted IC50 in the UCPS-low group (n = 23/26 drugs). This indicates that UCPS-high tumors have lower sensitivity to treatments. Three drugs have a higher sensitivity to UCPS-high patients: lapatinib (EGFR/HER2 inhibitor), OSI-027 (mTORC1/2 inhibitor) and pictilisib (pan-PI3K inhibitor). Both lapatinib and OSI-027 target growth-factor receptors or PI3K/mTOR signaling pathways.

Fig. 9A shows the top 10 most significant drugs (q = 0.0047-0.017). The predicted IC50 was lower for lapatinib (P = 1.1 × 10⁻⁴) and OSI-027 (P = 3.0 × 10⁻⁴) in high-risk patients. Nine out of 10 drugs have a lower predicted IC50 in UCPS-low patients, including nelarabine. This has the largest difference (P = 2.4 × 10⁻⁵). The median differences are small (mostly 0.15-0.47 ln units) and only 0.03 for ZM447439. When using the continuous UCPS score rather than the two risk groups (Fig. 9B), the 10 drugs showed the same differences. All ten correlation tests were statistically significant (P ≤ 9.9 × 10⁻⁵) and point in the same direction as comparing two risk groups. The predicted IC50 increases with the UCPS score for the eight drugs for which UCPS-low patients are more sensitive (ρ = 0.30-0.38) and decreases with the UCPS score for lapatinib (ρ = -0.30) and OSI-027 (ρ = -0.28).

**Fig. 9.**
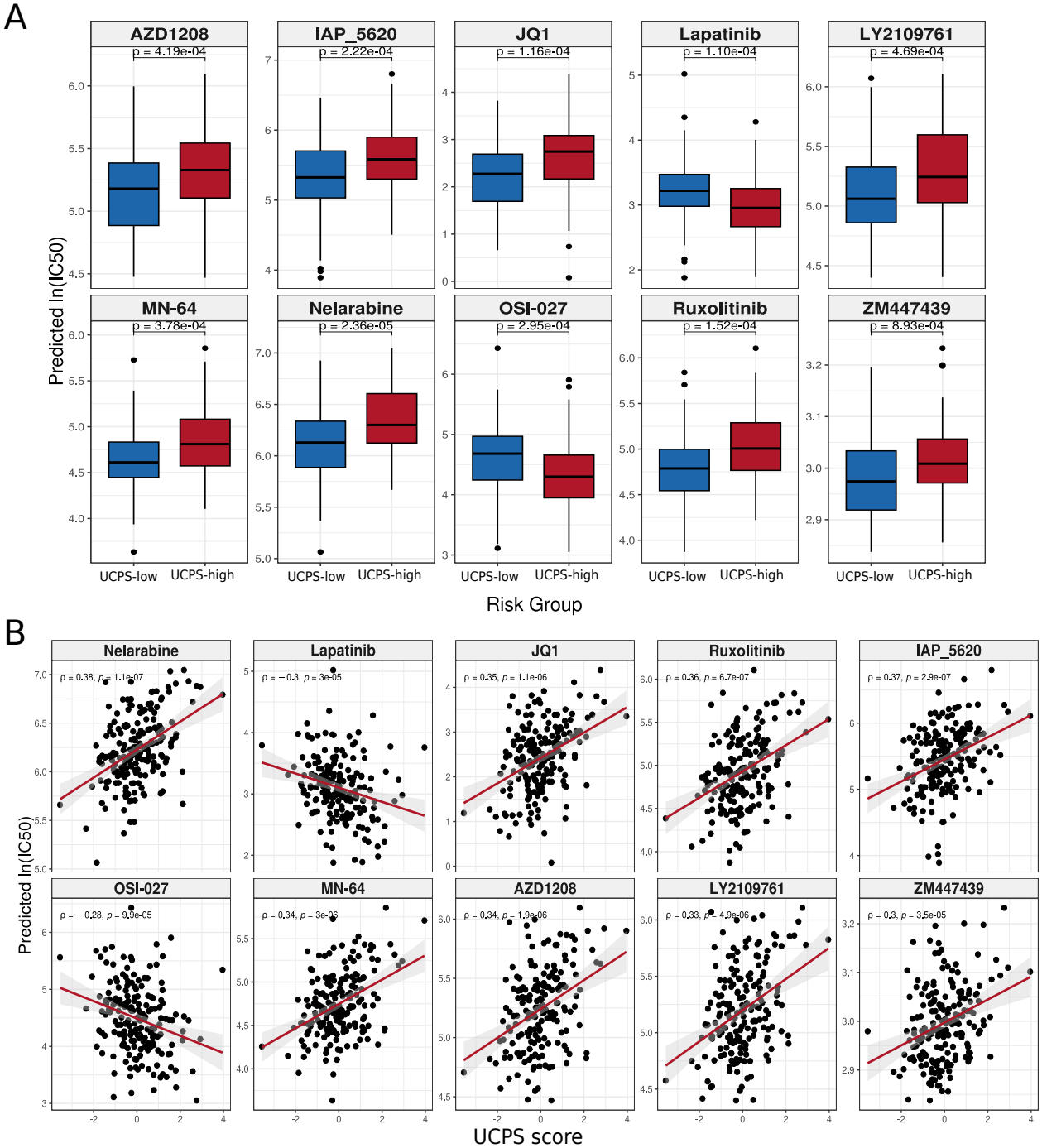
Predicted drug sensitivity in UCPS-high and UCPS-low tumours. (A) Predicted ln(IC50) of the top 10 most important drugs in UCPS-low (blue, n = 94) and UCPS-high (red, n = 93) TCGA patients. The lower the value, the more sensitive the drug is predicted to be. P values correspond to two-sided Wilcoxon rank-sum tests. All 10 drugs were significant (q < 0.05) after BH correction across 198 drugs. (B) Correlation of the risk score with the predicted ln(IC50) of the top 10 most important drugs. Lines represent linear fits with 95% confidence intervals.

## Discussion

The majority of published TNBC signatures have been based on bulk tumors. TCGA-BRCA was used as the discovery set for 42 of 62^55^. Mixed malignant, stromal and immune signals are inherent in bulk tumor profiles, and correlation and clustering may be influenced by tumor purity^17^. Using the contrast between UPS-high and UPS-low malignant epithelial cells for the UCPS anchors it to tumor-intrinsic biology from the start. The UCPS score showed prognostic value both in TCGA and in the two external cohorts, and in TCGA after correcting for age and stage. In the external cohorts, UCPS scores showed less discriminatory power than in TCGA. This is often seen when independent datasets are analyzed^56^.

We selected CNV-defined malignant cells to make up the contrast in UPS activity. The cells were defined using inferCNV as done in the original study on this cohort^4^ in order to exclude any part of the bulk arm of the contrast that was not included in the per-tumor definition. We preferred to determine cut-offs for each tumor separately as opposed to applying a single cut-off due to two-fold differences between thresholds between tumors processed in exactly the same way. We then split cells by score, as UPS activity varied within clusters, and malignant cells are typically spanned across continuous programs rather than discrete clusters^57^.

None of the six genes codes for a ubiquitin enzyme (E1, E2 or E3), a deubiquitinase or a proteasome subunit, meaning that the signature does not target the UPS machinery per se but the differential gene expression between UPS-High and UPS-Low cells. Of these, three are known to play roles in breast cancer. *PUF60* was identified as a splicing factor required for TNBC cell survival through CRISPR screens, with disruption of its RNA binding leading to smaller TNBC xenografts^58^. *RARRES1* functions as a tumor suppressor in TNBC^59^, with expression in cancer cells conferring better outcomes and predictive response to immune checkpoint inhibitors^60^. *KRT16* induces EMT and cell motility, and circulating tumor cells positive for K16 correlated with shorter relapse-free survival in metastatic breast cancer^61^. The remaining three genes are less well characterized. *EXOSC4* is a subunit of the RNA exosome necessary for pancreatic cancer cell survival^62^, *HELLS* is a DNA-repair chromatin remodeller^63^, and high levels of *ASPHD1* have been associated with longer survival in melanoma^64^.

High UCPS scores correlated with ribosome biogenesis, OXPHOS and MYC targets; low scores tracked interferon and cytotoxic lymphocyte signaling. MYC activation and OXPHOS correlate with poor outcome and chemoresistance^65–67^; stromal TILs are associated with good prognosis^68^; and epithelia with poor prognosis in GSE295934 had more active metabolism and translation^22^. Proteasome function is essential for TNBC cells^69^; however, the proteasome signal in UCPS-high tumors depends on 15 shared subunit genes, including five in the leading edge of Hallmark MYC targets V1, which suggests that the proteasome signal may follow MYC-driven biosynthesis. On the other hand, nucleoporins, not SUMO-conjugating enzymes, carry the SUMOylation sets in UCPS-low tumors. The deubiquitination set included USP18 and TNFAIP3. Thus these sets probably reflect nuclear pore and inflammatory genes more than UPS activity.

Two findings suggest a feature of the tumor cells rather than tissue composition. The model distinguished outcome (AUC 0.70, borderline rank-sum test) when applied unchanged to PanCK+ tumor epithelium and in TCGA, the UCPS groups differed in their immune composition rather than amount. UCPS-low tumors had greater M1 macrophages and activated and resting memory CD4+ T cells, and higher checkpoint gene expression of *CD274, PDCD1LG2, IDO1, TIGIT* and *BTLA*. Four of these five genes belong to the IFN-γ-related T cell-inflamed profile^70^. This suggests an active immune response. Activated memory T cells are associated with good outcomes in ER-negative breast cancer and TNBC^71,72^. UCPS-high tumors displayed increased numbers of Tregs and M0 macrophages that associated with poor prognosis^71^, and *TNFRSF18* (GITR) levels were high and primarily found on Tregs^73^. However, FOXP3+ infiltrates correlate with good prognosis in ER-negative patients^74^, which indicates an overabundance of Tregs might not confer enhanced suppressive activity. A greater epithelial score correlated with a lower percentage of adjacent immune infiltrates in GSE295934, consistent with the immunologically rich environment of this cohort’s long-term survivors22. Bulk profiles may average such a compartment-restricted difference away.

UPS activity impacted the intensity of malignant-TME communication more than its connectivity. UPS-high cells generated strong MIF signals towards CD74-expressing immune cells. In a murine TNBC model, tumor-derived MIF stimulated through CD74 expanded tolerogenic DCs and regulatory B cells^75^. UPS-low cells retained more MHC-II and HLA-F antigen-presentation interactions. High levels of MHC-II in TNBC have correlated with lymphocyte infiltration and improved progression-free survival^76^, consistent with weaker MHC-II signaling suggesting UPS-high cells are less immunogenic. HLA-F is difficult to interpret because it interacts with the inhibitory LILRB1^77^ and the activating KIR3DS1^78^. UPS-low cells received more extracellular-matrix and secreted signaling from CAFs, pericytes and endothelial cells, including laminin-integrin α6β4 and MDK-SDC2 interactions, while UPS-high cells reciprocally established a CD99-CD99 contact with CAFs. The strongest candidates for proteomic and spatial verification include MIF-CD74 signaling and tumor-cell antigen presentation.

Twenty-three of the 26 drugs that passed BH correction exhibited lower predicted IC50 in UCPS-low tumors. These ranged across unrelated classes such as a nucleoside analogue (nelarabine) and BET, JAK, PIM and IAP inhibitors, and the direction of change was identical for the ten drugs tested against the continuous score. The widespread shift represents a general level of drug sensitivity, a shared element of cell-line response^79^, better than 23 separate mechanisms, so we interpret the UCPS-high tumors as being generally less responsive to drugs. The remaining three drugs, which had lower predicted IC50 in UCPS-high tumors, are all targeting growth-factor receptor or PI3K/mTOR signaling: lapatinib, OSI-027 and pictilisib. In TNBC there was a similar dichotomy between a DNA replication stress signature favoring its high-risk patients by PI3K/mTOR and MAPK/ERK inhibitors, but conventional chemotherapy favored the low-risk ones^80^.

## Conclusion

UCPS is a six-gene signature, generated by comparing UPS-high and UPS-low malignant epithelial cells, that associates UPS activity of tumor cells with TNBC outcome. UCPS categorized overall survival in TCGA and external validation cohorts. In TCGA, UCPS was predictive of survival when accounting for age and stage. It distinguished between patients with extreme outcomes in a small spatial cohort (AUC 0.70) within PanCK+ tumor epithelium alone. UCPS-high tumors displayed upregulation of ribosome biogenesis, OXPHOS and MYC-target programs and weaker interferon and cytotoxic signaling pathways. They were also expected to be less sensitive to drugs in general. Lapatinib, OSI-027 and pictilisib target growth-factor receptor or PI3K/mTOR signaling pathways and were the exceptions. A pre-specified median cut-off with fixed gene weights and web application enable direct application to new cohorts. Future aspects include prospective analysis of cohorts with treatment and nodal data, larger spatial cohorts with time-to-event data, and testing of PI3K/mTOR inhibition in UCPS-high models.

## Acknowledgements

SSK is thankful to the University Grants Commission (UGC) for providing the monthly research fellowship. The authors are thankful to the Indian Institute of Technology Hyderabad (IITH) for providing the necessary infrastructure and PARAM Seva high-performance computing (HPC) facility.

## Author contributions

Sushree Sangita Kar, Rahul Kumar (Conceptualization, design, data acquisition, analysis, interpretation and writing of the manuscript draft). Both authors contributed to the article and approved the submitted version.

## Data availability

All single-cell, spatial and bulk transcriptomic data used in this study were publicly available. The scRNA-seq data were downloaded from the Gene Expression Omnibus (GEO, https://www.ncbi.nlm.nih.gov/geo) with accession GSE176078^4^. TCGA-BRCA expression and clinical data were downloaded from the Genomic Data Commons (GDC, https://portal.gdc.cancer.gov). The external validation cohorts were obtained from GEO with accessions GSE58812^25^ and GSE96058^26^. The GeoMx spatial dataset of TNBC long-term survivors and early deaths was obtained from GEO with accession GSE295934^22^.

## Code Availability

All code used for the analyses in this study is available at https://github.com/CGnTLab/UCPS-TNBC.

