## Supplementary figures for "Integrated single-cell and bulk transcriptomic analysis identifies a UPS-stratified cell-derived prognostic signature for triple-negative breast cancer"

\# Correspondence: [kar.sushree.sangita.15@gmail.com](mailto:kar.sushree.sangita.15@gmail.com" \t "_blank) and [rahulk@bt.iith.ac.in](mailto:rahulk@bt.iith.ac.in)

**Supplementary Fig. S1. inferCNV copy-number profiles of the six TNBC tumours.**

For each tumor, InferCNV was run using the non-epithelial cells of the same tumor as a reference. Inferred copy-number profiles of reference cells (top, coloured by cell type) and epithelial cells (bottom) are shown in order of chromosome and genomic position. Hierarchical clustering of epithelial cells within each tumor is shown. Relative gains (red) and relative losses (blue) of epithelial cells relative to the reference are shown. Color scales were determined independently for each tumor. Therefore colors are not directly comparable between panels. Epithelial cells are considered to be malignant if they have CNV values above the 95th percentile of the reference cells from the same tumor. Percentages and cut-off values are listed in Supplementary Table S2. No epithelial cells had copy-number values above the threshold in CID44041, though some shared gains can be seen in a minority of cells.

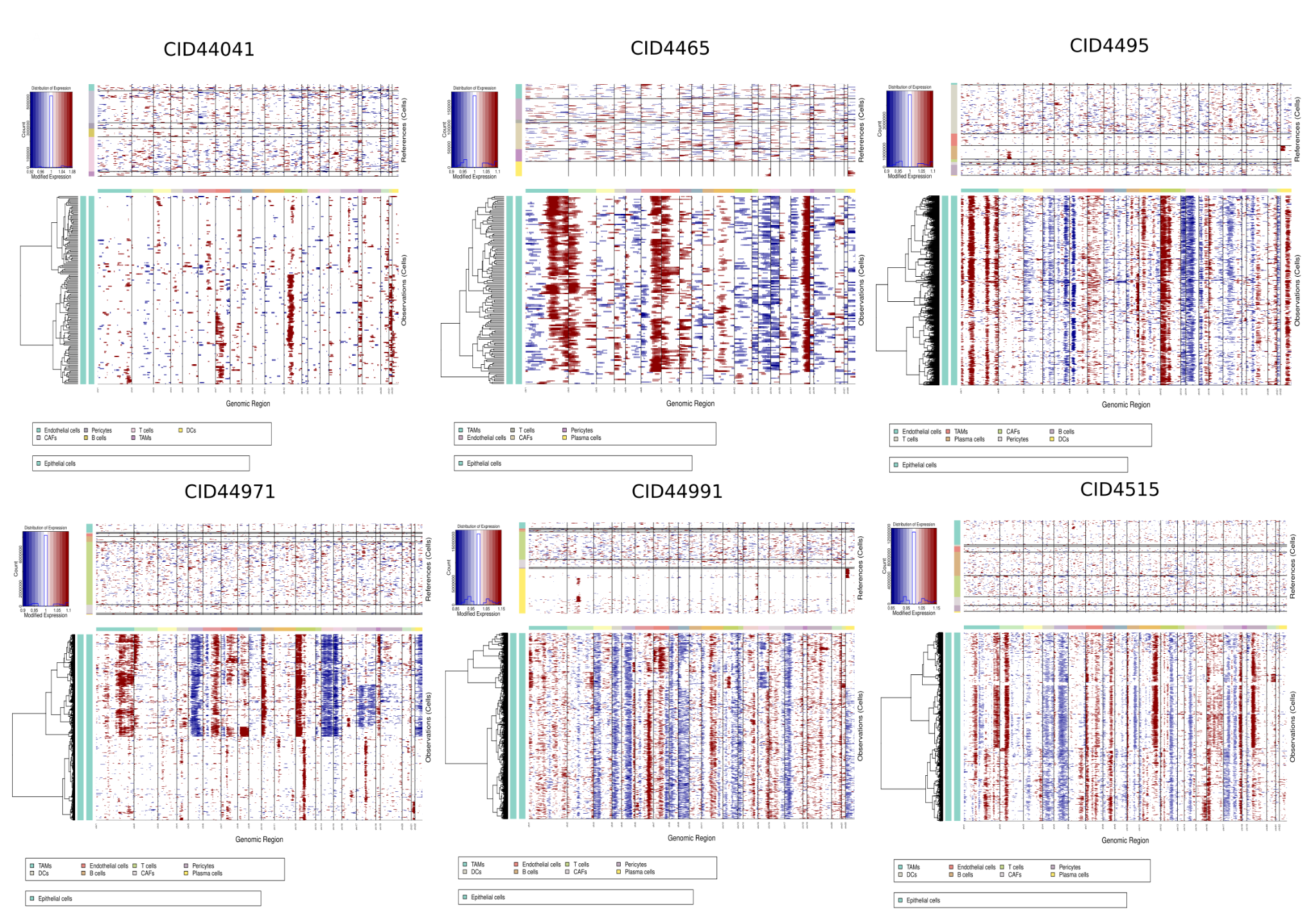

**Supplementary Fig. S2. Cell-cell communication between the two malignant states and the TME (CellChat).**

(A) Circle plots of the number (top) and strength (bottom) of inferred interactions between all cell groups. The width of the edge indicates the number/total strength of interactions. Edges are coloured by the sending cell group, and the size of nodes represents the number of cells in each group. (B) Outgoing (left) and incoming (right) signaling patterns. Colors represent the relative strength of each pathway across cell groups, with a scale in each pathway. Bars on top indicate the total signaling strength of each cell group, and bars on the right indicate the total strength of each pathway across all groups. (C) All significant ligand-receptor pairs sent from UPS-high and UPS-low cells to TME cell types. (D) All significant ligand-receptor pairs received by UPS-high and UPS-low cells from TME cell types. In C and D, dot color indicates the probability of communication, and dot size represents the P value obtained from the permutation test. Only pairs with P < 0.05 are shown. TME, tumor microenvironment; TAMs, tumor-associated macrophages; DCs, dendritic cells.

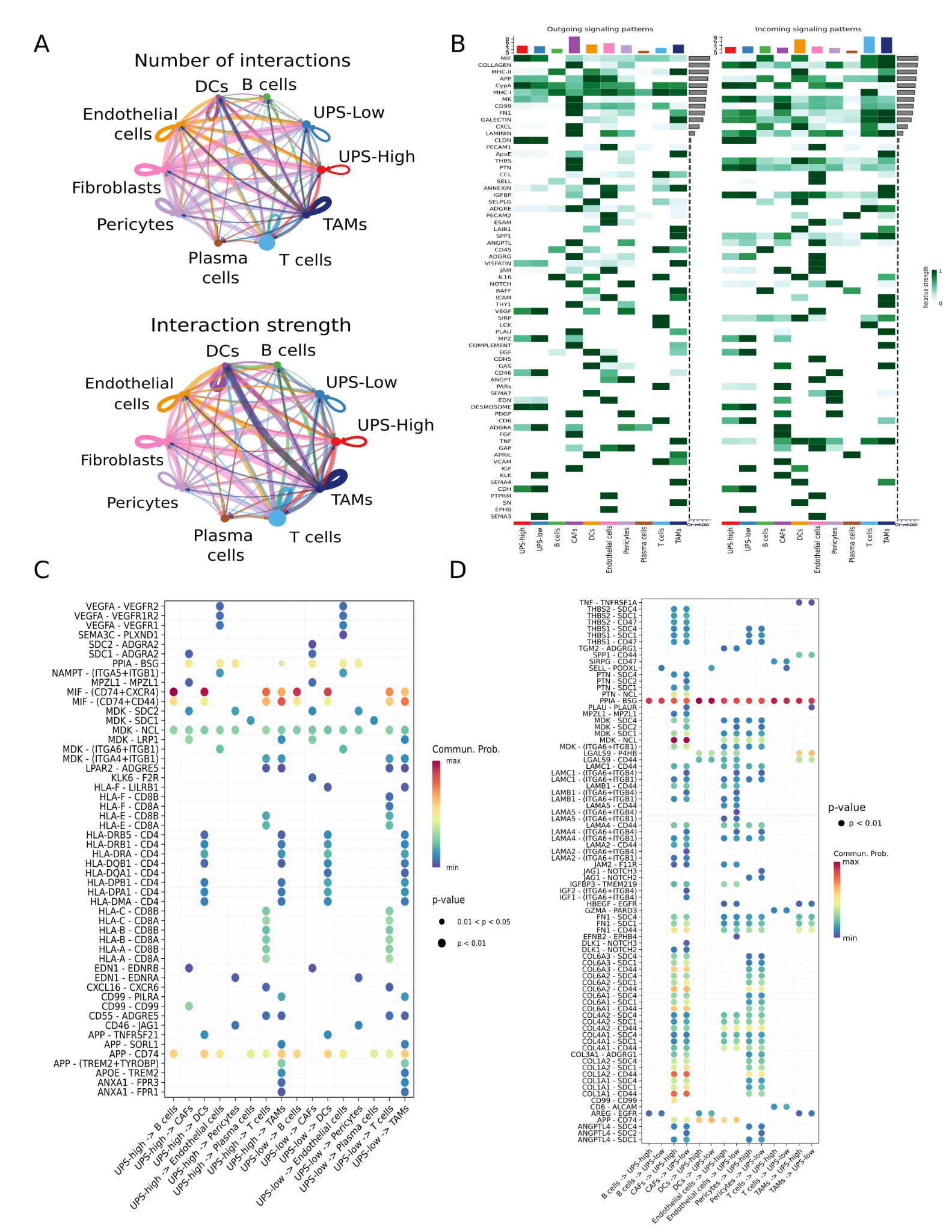

**Supplementary Fig. S3. Reactome and oncogenic signature gene sets enriched in UCPS-high and UCPS-low tumours.**
GSEA as in Fig. 7. (A) Reactome (244 gene sets with FDR < 0.05) and (B) MSigDB C6 oncogenic signatures (57 gene sets with FDR < 0.05): the 15 sets with the largest absolute NES in each direction, ordered by NES. A positive NES indicates enrichment in the UCPS-high group, and a negative NES enrichment in the UCPS-low group. Dot size shows the number of leading-edge genes, and colour shows -log10(FDR).
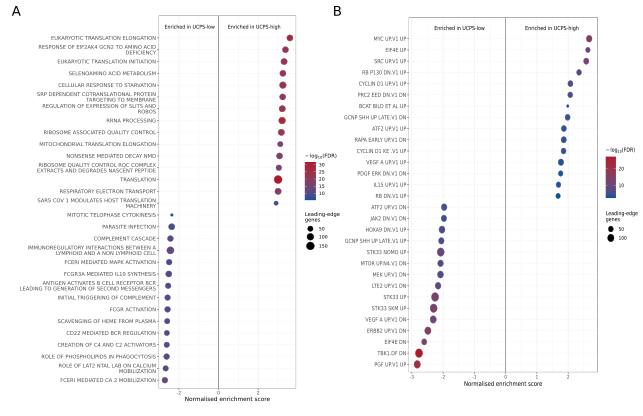

**Supplementary Fig. S4. Overall immune and stromal content and its relation to the UCPS score.**
 (A) ESTIMATE StromalScore, ImmuneScore and ESTIMATEScore in UCPS-high (n = 93) and UCPS-low (n = 94) TCGA basal-like tumours. P values are from two-sided Wilcoxon rank-sum tests. (B) Spearman correlation between the tumour (PanCK+) UCPS score and the PanCK− immune fraction in the GSE295934 GeoMx cohort (n = 32). Points are coloured by outcome group (GPx, long-term survivors; PPx, early deaths).

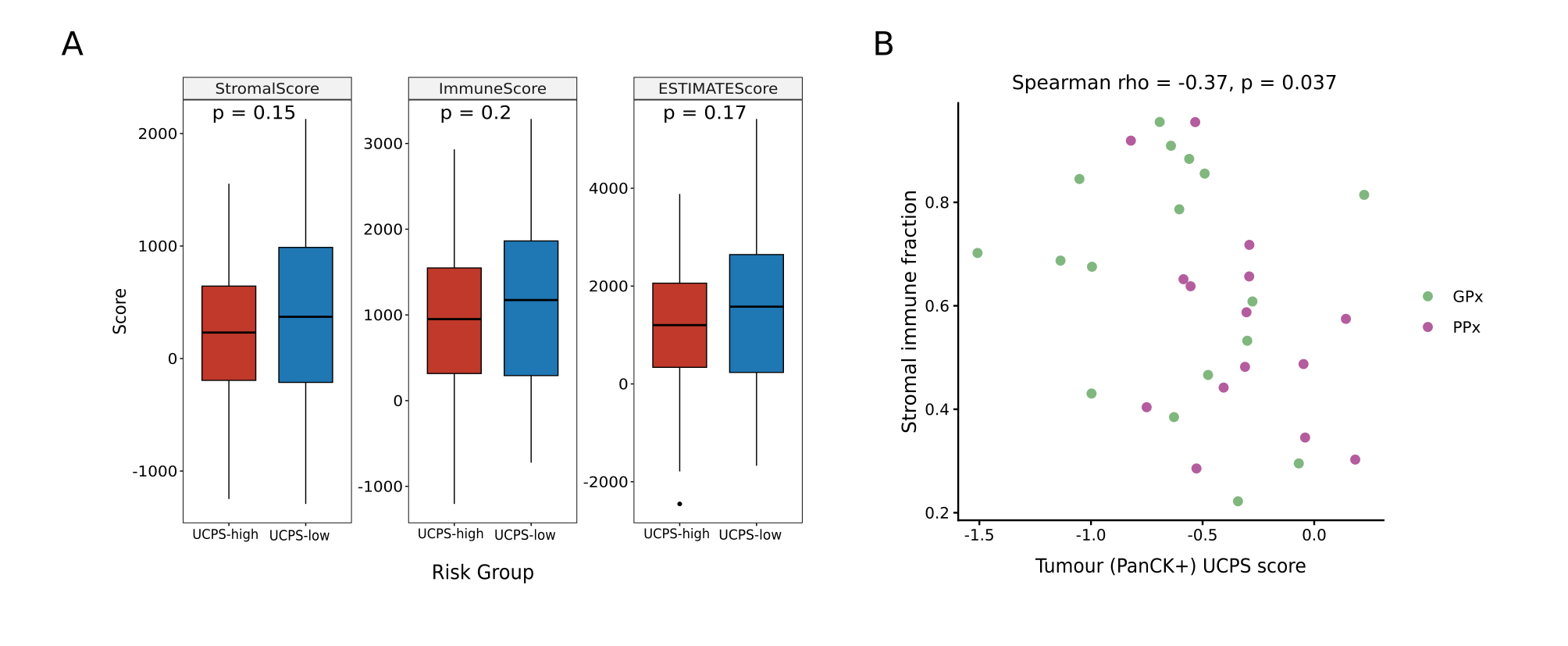
